# Sample-level re-analysis of public transcriptomic data on PMOS/PCOS, endometriosis and adenomyosis: one reproducible lesion signature

**DOI:** 10.64898/2026.11.28.769839

**Authors:** Hemant Deshpande, Sanika Misar, Jacob Ebnezer, Nidhi Aggarwal

## Abstract

Public transcriptomic data on endometriosis, adenomyosis and polyendocrine metabolic ovarian syndrome (PMOS; formerly polycystic ovary syndrome, PCOS) are routinely combined into consensus signatures, interaction networks and hub genes. In total, 129 differential-expression files from 81 Gene Expression Omnibus series were curated to 69, and each file’s comparison was verified against the sample records. Thirty-six needed a change: 21 were re-analysed, 9 moved to the matching stratum and 6 excluded. The final analysed atlas (64 files, 61 series, 979 samples) was aggregated by robust rank aggregation, and each consensus compared with equal-sized random gene lists. Only three of ten strata exceeded chance: ovarian lesions (354 consensus genes against a median of 161), other-site lesions and experimentally perturbed lesion stroma. Eutopic endometrium in endometriosis and adenomyosis, and all five aggregated PMOS/PCOS strata, were at chance, yet the two endometrial strata gave nominally significant interaction networks in which 71% and 86% of genes had no edge. The lesion signatures held in held-out lesion data (76.2–92.7% of genes changed in the same direction; area under the curve 0.72–0.87), and ovarian and other-site lesions shared 18 consensus genes, including PTGIS. Without verification, three misplaced files would have produced an overlap between eutopic endometrium and ovarian lesions. In one PMOS/PCOS dataset (twelve women, five samples each), treating the samples as independent gave 408 significant genes, but random regroupings of the same women gave a median of 319.5; analyses with the woman as the unit gave 4–69 genes, none significantly beyond chance. A reporting checklist is proposed.

## Introduction

Polyendocrine metabolic ovarian syndrome (PMOS), previously named polycystic ovary syndrome (PCOS) [1], endometriosis and adenomyosis are common gynaecological conditions [2–4]. Each has been profiled in many small transcriptomic studies, and the public data from these studies are now routinely combined: differential-expression lists are merged, submitted to protein–protein interaction networks [5], ranked for hub genes [6, 7] and offered as candidate biomarkers or shared mechanisms between conditions [8–11].

Such analyses rest on the public data supporting the comparisons drawn from them. Evidence that they often do not is accumulating. A systematic review of 74 endometrial transcriptome studies found that differentially expressed genes were rarely reproduced between studies, that participant details such as menstrual cycle length were often unreported, that fertility status was frequently undefined and that hormone treatments differed between studies [12]; cycle phase alone can outweigh disease in endometrial data [13]. Network centrality partly reflects how intensively a gene has been studied rather than its role in disease [14]. And when one person contributes several samples, analyses that treat those samples as independent overstate significance [15].

Here, the public data on these three conditions were re-analysed from the sample level upwards. A ledger of 129 differential-expression files was generated and curated to 69, and the comparison made by every file was verified against the GEO sample records before aggregation. The questions are: which comparisons the public data actually allow; which consensus signals exceed what random gene lists produce and hold in held-out data; whether network statistics separate real signals from chance; and, in one dataset in which each woman was sampled five times, how much the handling of repeated samples changes the result.

## Materials and methods

### Data assembly

Gene Expression Omnibus (GEO) series comparing PMOS/PCOS, endometriosis or adenomyosis with a reference group were identified and recorded in a ledger of 129 differential-expression files from 81 series. Both names of the condition are given as PMOS/PCOS [1]; the source studies and the stratum identifiers of the data files (for example, PCOS-Adipose) use the former name. Each file was generated in-house from public data to one written output format (gene symbol, log2 fold change, p-value, adjusted p-value, number of samples): DESeq2 [16] for count data and limma [17] for microarray data. Of the 129 files, 52 were not carried forward at intake: 43 were further versions of a series already represented (two of them under the wrong tissue), 2 re-used samples already included, 2 measured non-coding RNA rather than bulk mRNA, and 5 could not be used as supplied (unreadable delimiters or headers, probe identifiers lost, or CodeLink arrays that were not re-processed). Nine more were removed during curation: 3 compared treatments without a disease-versus-control contrast, 2 had too few significant genes (6 and 16), 1 had capped fold changes, 1 could not be reproduced from its source data, 1 held only non-coding RNA arms with usable p-values missing, and 1 was replaced by a full-model analysis of the same series. This left 69 curated files (68 ledger files and the full-model analysis) in 26 strata, defined as disease × tissue. The ledger, with the reason recorded for every file, is deposited [18]; per-file details of the final analysed atlas are given in Online Resource 1.

### Sample-level verification of each comparison

Each of the 69 curated files was checked at sample level against the GEO sample records (title, source, characteristics and description fields) and, where needed, the original publication. The comparison actually made by each file was classified as disease versus control, lesion versus endometrium, treatment comparison, mixed arm (one arm containing more than one tissue or group), other factor, or unknown. Each file was then assigned one action: include unchanged, re-analyse from the source data with the corrected comparison, move to the stratum matching its comparison, or exclude (Online Resource 2).

### Re-analysis rules

Files marked for re-analysis were re-analysed from GEO series matrices (microarrays) or raw counts (RNA sequencing). The platform was taken from the GPL accession, never from a free-text field. Microarray data were analysed with limma after the GEO2R log rule, with probes averaged per gene symbol. Count data were analysed with DESeq2 after keeping genes with at least 10 counts in at least as many samples as the smaller arm. When a woman contributed more than one sample, either one sample per woman was used or the woman was entered in the model as a pairing term; a woman appearing in both arms of an unpaired comparison was refused by the analysis code. Each re-analysis was checked by a second, independent analysis route. Three series yielded a second comparison on re-analysis (GSE47360: eutopic endometrium and endometrioma, each against controls; GSE155489: oocytes and cumulus cells; GSE25628: eutopic endometrium against endometrium of healthy women, besides its lesion file), and two files were removed after re-analysis (GSE124226, because of duplicated samples; GSE84958, re-analysed with one sample per woman (7 vs 8 women), because its result was dominated by a global shift: 404 of its 409 significant genes were lower in PMOS/PCOS, and the median log2 fold change across all genes was −1.23). The final analysed atlas comprises 64 files from 61 series in 24 strata (979 samples analysed, summed per file).

### Gene names

Before aggregation, gene names were made uniform across all files with one fixed rule, using org.Hs.eg.db 3.22 and the HGNC symbol file [19]. A name that is the official symbol of exactly one gene was kept; otherwise, a name that is an alias of exactly one gene was replaced by that gene’s current symbol; otherwise, for an alias of several genes, the HGNC previous symbol of exactly one of those genes was used. The 37 mitochondrially encoded genes, which the files name without the MT- prefix, were assigned from a fixed list. Names not identified in this way, mostly probe and transcript identifiers, were kept as given. When two rows of one file reached the same gene, each row kept its own name, so no file gained a repeated name. Of 213,730 distinct names in the 88 results files used (aggregation, validation and GSE171507 files), 43,615 were identified, and 59,953 rows were renamed. The name map is deposited with the data.

### Design availability

For each of the 61 series, the comparisons that its GEO samples allow were recorded from the GEO sample descriptions alone, under rules fixed before classification: disease versus healthy control; lesion versus endometrium; paired (the same women in both arms, shown by donor identifiers or explicit pairing); treatment or perturbation; cultured cells; and other factors such as cycle phase or body mass index. A field was recorded as unclear when the descriptions did not settle it. Two independent classifications were made and every disagreement was resolved against the raw sample records (Online Resource 3).

### Consensus by robust rank aggregation

Within each stratum, each file with at least 1,000 usable genes and at least one gene at adjusted p < 0.05 contributed the list of its significant genes ranked by p-value. Lists were combined with RobustRankAggreg [20] (RRA method; N = number of distinct genes across the contributing lists, here called the stratum universe). Strata with at least two contributing files were aggregated. Genes with an RRA Score < 0.05 formed the consensus; genes with Score < 0.05 divided by the universe size were called Bonferroni-significant (Online Resource 4).

### Comparison with chance

For each aggregated stratum, the consensus size was compared with the consensus sizes obtained when each contributing file’s list of significant genes was replaced by a random list of the same length drawn from the genes that file measured, and the random lists were aggregated in the same way (500 runs, fixed seed). The empirical p-value is (1 + number of random runs reaching the observed size) / 501.

### Networks, hubs and enrichment

Consensus genes were submitted to the STRING v12 interface (Homo sapiens, minimum interaction score 0.700, no added interactors) [5] (Online Resource 5). Expected edge counts and enrichment p-values are those reported by STRING. Consensus genes not mapped by STRING, including four current symbols that STRING v12 did not recognise (ARLN, CMKLR2, PGCKA1, SPMIP11), were counted as without an edge. Hub genes were ranked by maximal clique centrality (MCC) as implemented in cytoHubba [6]; all genes tied at the tenth MCC value are reported. The Spearman correlation between node degree (zero for genes without an edge) and reproducibility, expressed as −log10 RRA Score, was computed over all consensus genes. Functional enrichment used g:Profiler (g:SCS correction, stratum universe as background) [21] for Gene Ontology, KEGG, Reactome and WikiPathways, excluding the root terms of KEGG and WikiPathways; a second route recomputed Gene Ontology terms from org.Hs.eg.db 3.18 and curated pathways from MSigDB gene sets with an independent hypergeometric test. Gene set enrichment analysis used fgsea [22] with Hallmark, KEGG and Gene Ontology biological-process sets [23], ranking genes by the sign of the median log2 fold change times −log10 RRA Score (Online Resource 6); gseapy prerank with the same gene sets and settings was the second route.

### Validation of the lesion signatures

The ovarian-lesion and other-site-lesion consensus signatures were tested in data held out from every lesion stratum. GSE141549 [24] (expression arrays; the authors’ normalised table, probes averaged per gene symbol, limma) gave four comparisons: endometrioma against endometrium of women without endometriosis (18 against 27 women), endometrioma against eutopic endometrium of the same women (17 pairs, matched through the series’ supplementary sample-link file; paired model), peritoneal lesions against the same controls (31 against 27) and deep lesions against the same controls (15 against 27). Medication-phase and replicate arrays were excluded, and no woman appeared in both arms of an unpaired comparison. The endometrium arrays of GSE141549 contribute to the eutopic-endometrium stratum of the atlas but to no lesion stratum; they served only as the reference arm.

GSE105764 [25] (RNA sequencing counts; DESeq2 with the woman as a term) compared ectopic with eutopic endometrium in eight women. Neither the lesion arrays of GSE141549 nor any sample of GSE105764 is part of an atlas file. The atlas direction of each gene was the sign of its median log2 fold change across the contributing files of its stratum. Two pre-specified statistics were computed per signature: the proportion of measured genes changed in the same direction as in the atlas (one-sided binomial test) and the area under the curve (AUC) for the rank of signature genes among all genes ordered by p-value (one-sided Wilcoxon rank-sum test). Because genes are correlated, the p-values are nominal; the proportion and the AUC are the reported effect sizes. Leave-one-out analyses removed each contributing file in turn and recomputed the consensus. The adenomyosis consensus was tested in the same way in GSE244236 [26], endometrial organoids from women with adenomyosis and from controls (29 samples) (Online Resource 7).

### Overlap between strata

Each pair of the nine aggregated strata other than the perturbation stratum (36 pairs) was compared with a one-sided hypergeometric test restricted to the genes present in both strata. A pair was considered testable when both strata carried at least 20 consensus genes within the shared genes; Benjamini–Hochberg correction was applied across testable pairs (Online Resource 8).

### Case study: twelve women sampled five times (GSE171507)

GSE171507 [27] contains endometrial stromal cells from six women with PMOS/PCOS and six controls, each cultured under five hormone conditions (60 samples), plus 12 technical repeats from one control woman. Among the curated files it was used twice: as the stratum file of PMOS/PCOS endometrial stroma (vehicle samples; 15 samples, matching the 12 women plus the three vehicle technical repeats of one woman) and, for a same-tissue cross-disease comparison, as a 60-sample recount modelled with hormone condition and disease. In the final analysed atlas the stratum file was replaced by a vehicle-only re-analysis with one sample per woman. The authors’ GEO count matrix (60 samples; technical repeats not used) was analysed in four ways (Online Resource 9): (1) DESeq2 with condition + disease and no term for the woman (the model of the curated 60-sample recount); (2) DESeq2 on the vehicle samples only, one per woman (6 versus 6), with size factors estimated on these 12 samples; (3a) limma-voom with condition + disease and the woman as a blocking factor (genes kept by filterByExpr on the design matrix, TMM normalisation, duplicateCorrelation run twice) [28, 29]; and (3b) DESeq2 after summing each woman’s five samples (6 versus 6). Each analysis was calibrated by relabelling: disease labels were reassigned between women so that six women formed each group, the true assignment excluded (461 possible relabellings). All four analyses were run on 60 relabellings drawn at random (fixed seed), and analyses 2 and 3b, which are fast, on all 461. The empirical p-value is (1 + number of relabellings reaching the observed gene count) / (1 + number of relabellings). The share of each gene’s variance explained by disease, by the woman within disease group, and by hormone condition was estimated by sequential sums of squares on variance-stabilised counts.

### Software and reproducibility

Analyses used R 4.3–4.5 with DESeq2 1.42, limma 3.58, edgeR 4.0, RobustRankAggreg, fgsea 1.36, gprofiler2 0.2.4, msigdbr 26.1 and org.Hs.eg.db 3.22 (gene names) and 3.18 (Gene Ontology second route), and Python 3 with pandas, SciPy, NetworkX and gseapy 1.3.1. Every number computed in-house was produced by two independent routes (own code and an independent re-implementation); STRING edge counts and p-values were taken from STRING itself. Analysis scripts were tested on simulated data with known answers before use. Files, scripts and the complete record are deposited at Zenodo [18].

## Results

### Sample-level verification changed 36 of 69 files

Of the 69 curated files, 41 compared disease with control, 8 compared lesion with endometrium, 7 compared treatments, 5 had one arm mixing tissues or groups, 1 compared another factor, and for 7 the comparison could not be established from the file (Table 1). Thirty-three files were used unchanged; 21 were re-analysed with the corrected comparison, 9 were moved to the stratum matching their comparison, and 6 were excluded; after re-analysis, three series contributed a second comparison and two files were removed, giving the 64 files of the final analysed atlas (Fig. 1). Four of the moved or excluded files had been placed in the eutopic-endometrium stratum. One compared treatments and was moved to the perturbation stratum; in the other three, lesion tissue entered the comparison: in one, the disease arm contained lesions as well as eutopic endometrium; in another, broad-ligament lesions were compared with eutopic endometrium and no control group existed; in the third, lesions were compared with endometrium from healthy donors. With these three files in their original placement, eutopic endometrium and ovarian lesions shared 17 consensus genes against 5.21 expected (p = 1.6 × 10^−5^); with each file placed by its verified comparison, they shared 2 against 3.17 (p = 0.83) (Online Resource 8).

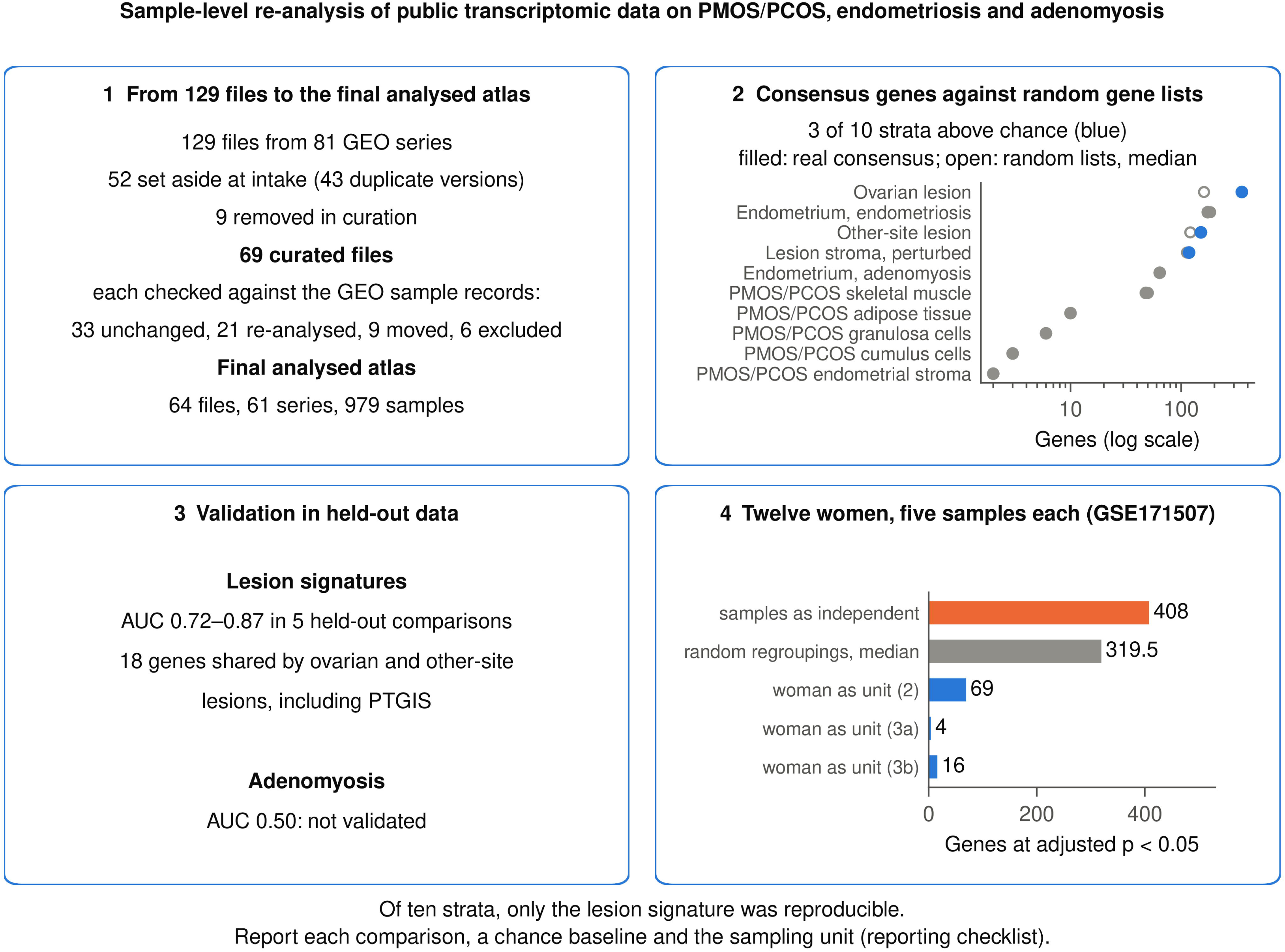

**Fig. 1.**
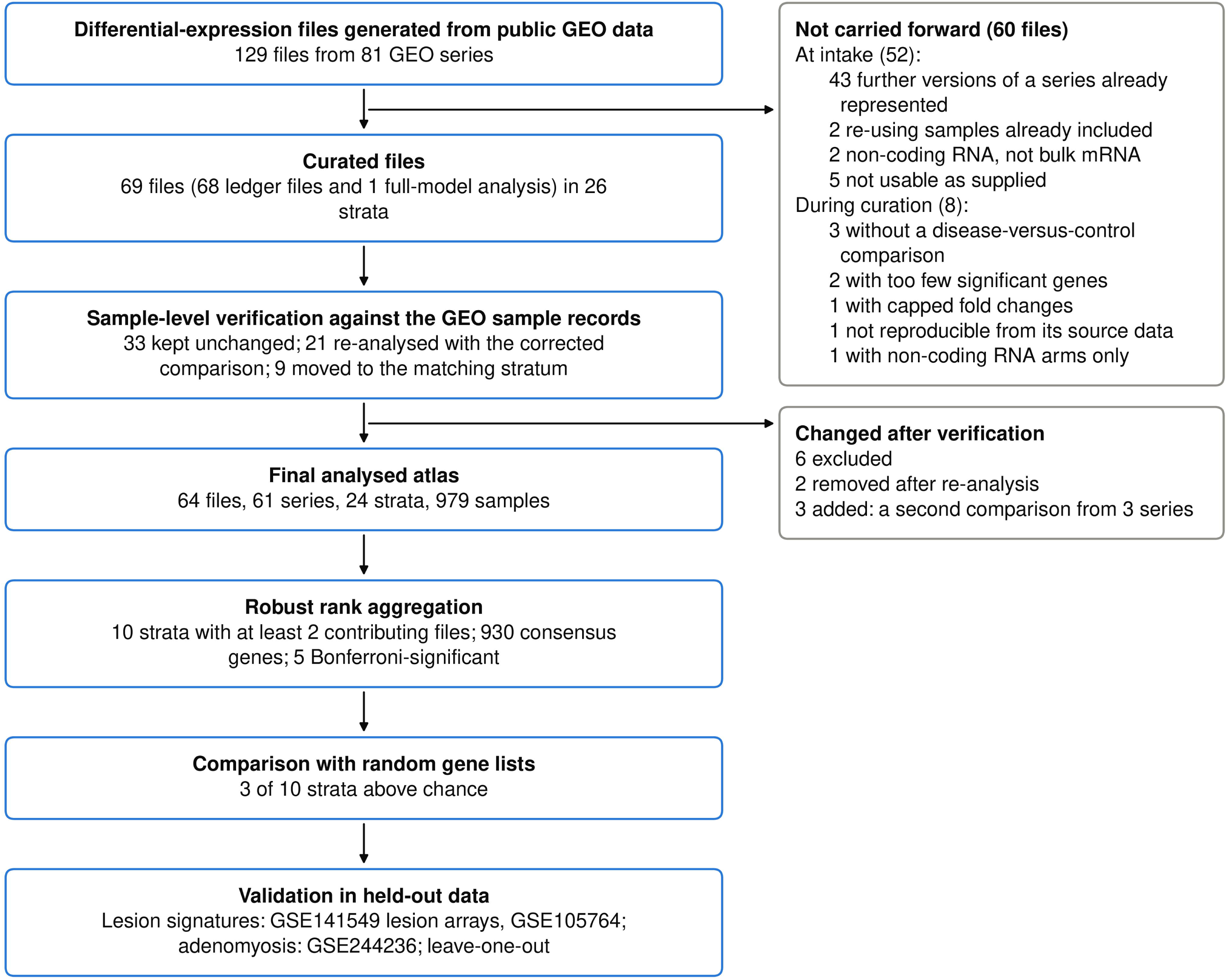
From the 129-file ledger to the final analysed atlas. Left, the main steps with the files, series, strata or genes carried forward; right, the files not carried forward (reasons in Materials and methods) and the changes made after sample-level verification. The 64 files of the final analysed atlas are the 63 files not excluded, minus 2 files removed after re-analysis, plus 3 second comparisons from re-analysed series. All numbers are computed from the ledger, the verification table and the final atlas files

**Table 1.** Sample-level verification of the 69 curated files: comparison actually made (rows) by action taken (columns); per-file details in Online Resource 2.

| **Comparison made<sup>a</sup>** | **Include** | **Re-analysed<sup>c</sup>** | **Move<sup>d</sup>** | **Exclude** | **Total** |
|---|---|---|---|---|---|
| Disease vs control | 29 | 9 | 0 | 3 | 41 |
| Lesion vs endometrium | 2 | 2 | 4 | 0 | 8 |
| Mixed arm<sup>b</sup> | 0 | 3 | 0 | 2 | 5 |
| Other factor | 0 | 1 | 0 | 0 | 1 |
| Treatment comparison | 2 | 0 | 5 | 0 | 7 |
| Not established | 0 | 6 | 0 | 1 | 7 |
| Total | 33 | 21 | 9 | 6 | 69 |

<sup>a</sup> Established from the GEO sample records and, where needed, the source publication
<sup>b</sup> One arm containing more than one tissue or group
<sup>c</sup> Re-analysed from the source data with the corrected comparison
<sup>d</sup> Assigned to the stratum matching the comparison

### The designs that exist

Across the 61 series of the final analysed atlas, the GEO sample descriptions showed a disease-versus-healthy comparison in 48, a lesion-versus-endometrium comparison in 9, and a paired comparison shown by donor identifiers in 3 (unclear in 14) (Fig. 2). No lesion-versus-endometrium series showed pairing in its sample descriptions; for GSE141549, pairing of lesions with the same women’s endometrium was available only from a supplementary sample-link file. Sixteen series compared treatments, 16 used cultured cells, and 20 carried another factor such as cycle phase or body mass index.

**Fig. 2.**
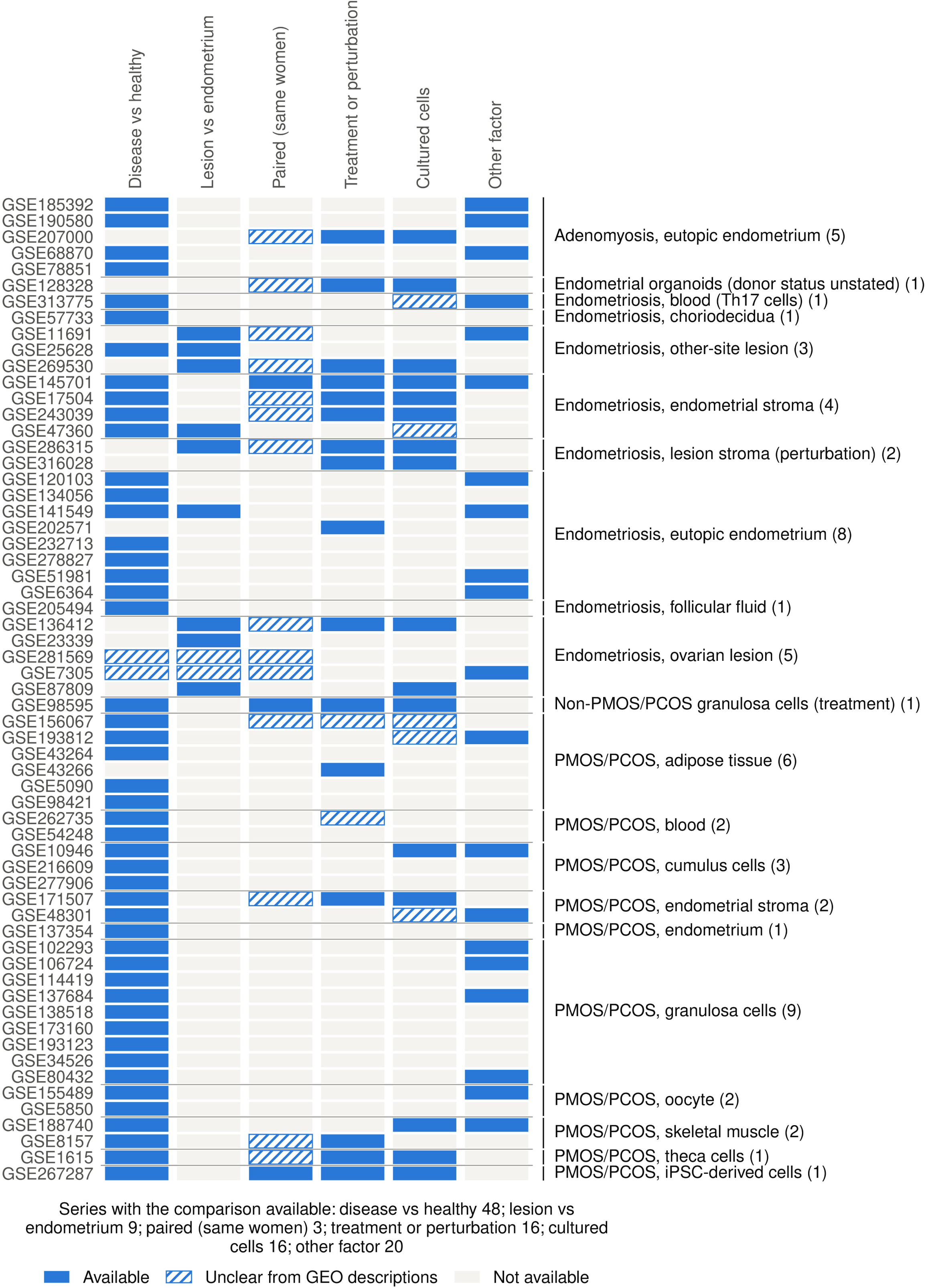
Comparisons that the GEO samples allow, for the 61 series of the final analysed atlas. Each row is one GEO series, grouped by disease and tissue (number of series in brackets); each column is one design type. Filled cells: available; hatched cells: not settled by the GEO sample descriptions; pale cells: not available. Paired means the same women in both arms, shown by donor identifiers or explicit pairing in the sample descriptions. A series can allow more than one design. The totals under the panel count series with the design available

### Three of ten strata exceed chance

Ten strata had at least two contributing files and were aggregated, giving 930 consensus genes (812 without the perturbation stratum) and five Bonferroni-significant genes, all in ovarian lesions: PTGIS, VCAM1, GATA4, CFH and STAR (Table 2). Only three strata produced more consensus genes than random gene lists of the same sizes: ovarian lesion (354 against a median of 161; empirical p = 0.002), other-site lesion (151 against 121; p = 0.002) and the lesion-stroma perturbation stratum (118 against 113; p = 0.024) (Fig. 3). Eutopic endometrium in endometriosis (174 against 183; p = 0.93), eutopic endometrium in adenomyosis (64 against 64; p = 0.69) and all five aggregated PMOS/PCOS strata were at chance; the other five PMOS/PCOS tissues had fewer than two contributing files. In ovarian lesions, 296 of the 354 consensus genes were significant in at least two files with the same direction in all of them; in eutopic endometrium, 53 of 174.

**Fig. 3.**
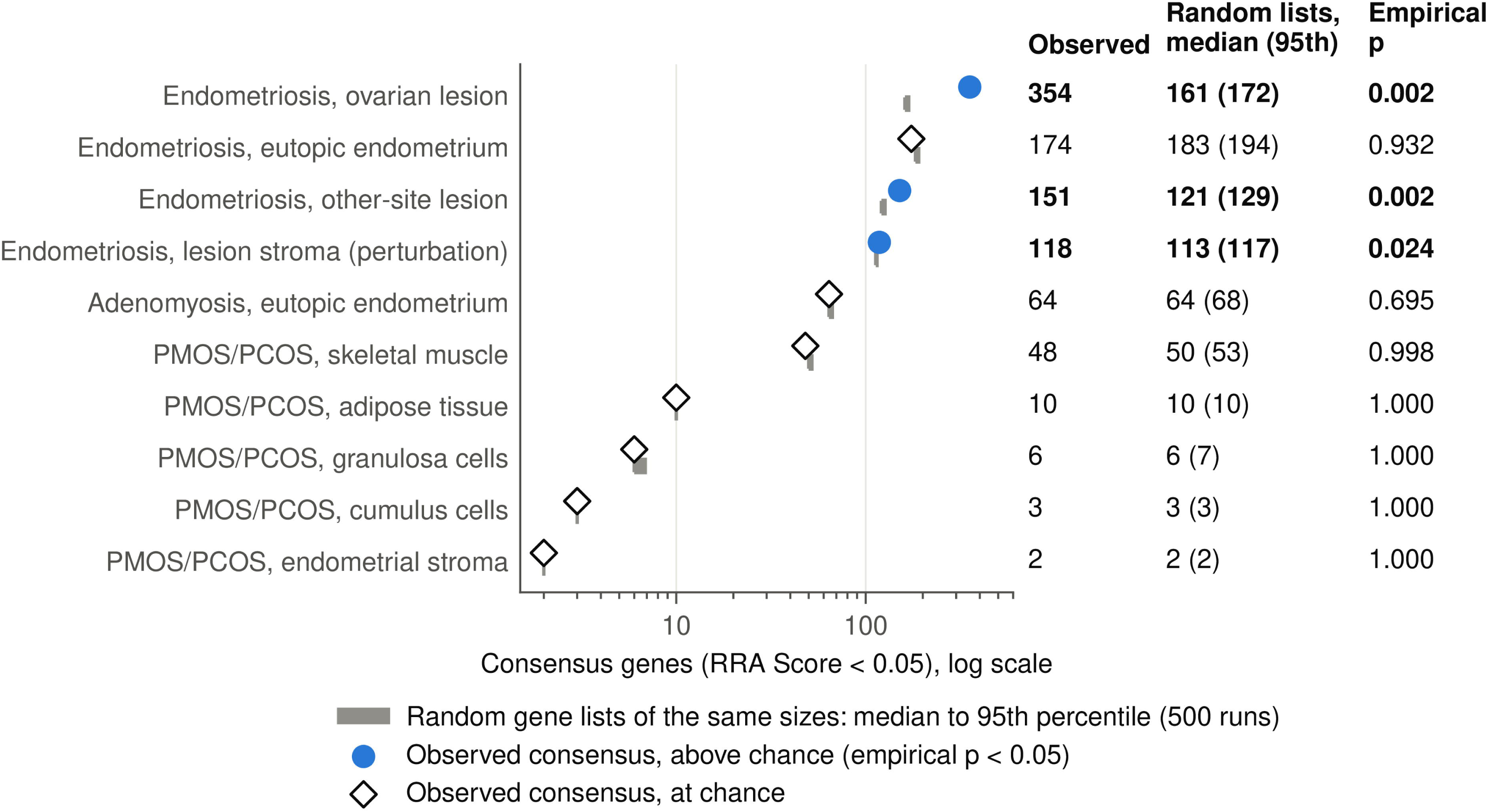
Consensus size against random gene lists. For each of the ten aggregated strata, the observed number of consensus genes (RRA Score < 0.05) is shown against the consensus sizes obtained when each contributing file’s significant genes were replaced by a random list of the same length drawn from the genes that file measured (500 runs; grey bar below each observed value, from the median, marked by a tick, to the 95th percentile). Filled circles: empirical p < 0.05; open diamonds: at chance. Log scale. The columns on the right give the observed consensus size, the random-list median (95th percentile) and the empirical p-value; strata above chance in bold

**Table 2.** The ten aggregated strata of the final analysed atlas: consensus size against random gene lists, network diagnostics and held-out validation.

| **Stratum** | **Files contributing / total<sup>a</sup>** | **Samples** | **Consensus genes** | **Random lists, median (95th percentile)<sup>b</sup>** | **Empirical p<sup>c</sup>** | **Bonferroni genes** | **Genes without an edge, %<sup>d</sup>** | **STRING p<sup>e</sup>** | **Held-out validation<sup>f</sup>** |
|---|---|---|---|---|---|---|---|---|---|
| Adenomyosis, eutopic endometrium | 3/4 | 47 | 64 | 64 (68) | 0.695 | 0 | 85.9 | 0.004 | No; AUC 0.50, 36/60 same direction |
| Endometriosis, other-site lesion | 3/3 | 38 | 151 | 121 (129) | 0.002 | 0 | 68.2 | 0 | Yes; AUC 0.72–0.80 (5 comparisons) |
| Endometriosis, lesion stroma (perturbation) | 2/2 | 12 | 118 | 113 (117) | 0.024 | 0 | 60.2 | 0 | No held-out data |
| Endometriosis, eutopic endometrium | 5/8 | 360 | 174 | 183 (194) | 0.932 | 0 | 71.3 | 0.012 | No held-out data |
| Endometriosis, ovarian lesion | 6/6 | 74 | 354 | 161 (172) | 0.002 | 5 | 60.5 | 0 | Yes; AUC 0.73–0.87 (5 comparisons) |
| PMOS/PCOS, adipose tissue | 2/5 | 52 | 10 | 10 (10) | 1.000 | 0 | 100.0 | 1 | No held-out data |
| PMOS/PCOS, cumulus cells | 3/4 | 74 | 3 | 3 (3) | 1.000 | 0 | 100.0 | 1 | No held-out data |
| PMOS/PCOS, endometrial stroma | 2/2 | 20 | 2 | 2 (2) | 1.000 | 0 | 100.0 | 1 | No held-out data |
| PMOS/PCOS, granulosa cells | 3/9 | 78 | 6 | 6 (7) | 1.000 | 0 | 100.0 | 1 | No held-out data |
| PMOS/PCOS, skeletal muscle | 2/2 | 36 | 48 | 50 (53) | 0.998 | 0 | 100.0 | 1 | No held-out data |

<sup>a</sup> Contributing: at least 1,000 usable genes and at least one gene at adjusted p < 0.05
<sup>b</sup> Each contributing file's significant genes replaced by a random list of the same length from the genes it measured (500 runs)
<sup>c</sup> (1 + runs reaching the observed size)/501
<sup>d</sup> STRING v12, interaction score ≥ 0.700; genes not mapped by STRING counted as without an edge
<sup>e</sup> Protein–protein interaction enrichment p-value as reported by STRING, two significant digits; 0 = printed as 0 by STRING, i.e. below its printing limit
<sup>f</sup> Range of the area under the curve (AUC) over the held-out comparisons (Fig. 6); adenomyosis: GSE244236 organoids

### Network statistics do not separate signal from chance

The two strata at chance still produced nominally significant protein–protein interaction networks: eutopic endometrium (45 edges against 31 expected; p = 0.012; 71% of genes without an edge) and adenomyosis (9 against 3; p = 0.004; 86% without an edge) (Fig. 4). The three strata above chance had 60–68% of genes without an edge. In ovarian lesions, reproducibility and network degree were weakly related (Spearman ρ = 0.12; p = 0.021): PTGIS, the most reproducible gene, had no edge, and 8 of the 20 most reproducible genes were isolated (Fig. 5). The highest maximal-clique scores belonged to a five-gene HOX clique (HOXB6, HOXB7, HOXC4, HOXC5, HOXC6; MCC 24–25) in ovarian lesions and to collagen and integrin genes in other-site lesions (COL1A1 35, ITGA5 30, ITGB8 28) (Online Resource 5). In eutopic endometrium the tenth MCC value was shared by 12 genes, so a top-10 list contained 21 genes. g:Profiler returned 12 curated-pathway terms (ovarian lesion 4, other-site lesion 2, adenomyosis 3, perturbation stratum 2, eutopic endometrium 1; none in PMOS/PCOS strata). The independent test on MSigDB sets confirmed 4 (extracellular matrix organization in other-site lesions and in lesion stroma; interleukin and cytokine signalling in adenomyosis); 4, including the eutopic-endometrium term and the three ovarian-lesion terms present in MSigDB, were not significant, and 4 have no MSigDB counterpart (Online Resource 6). Gene set enrichment analysis gave 77 significant sets, 57 of them in the perturbation stratum (74 of the 77 also significant with gseapy, a second implementation); because 57–83% of each ranked list was tied at zero, these were not interpreted further.

**Fig. 4.**
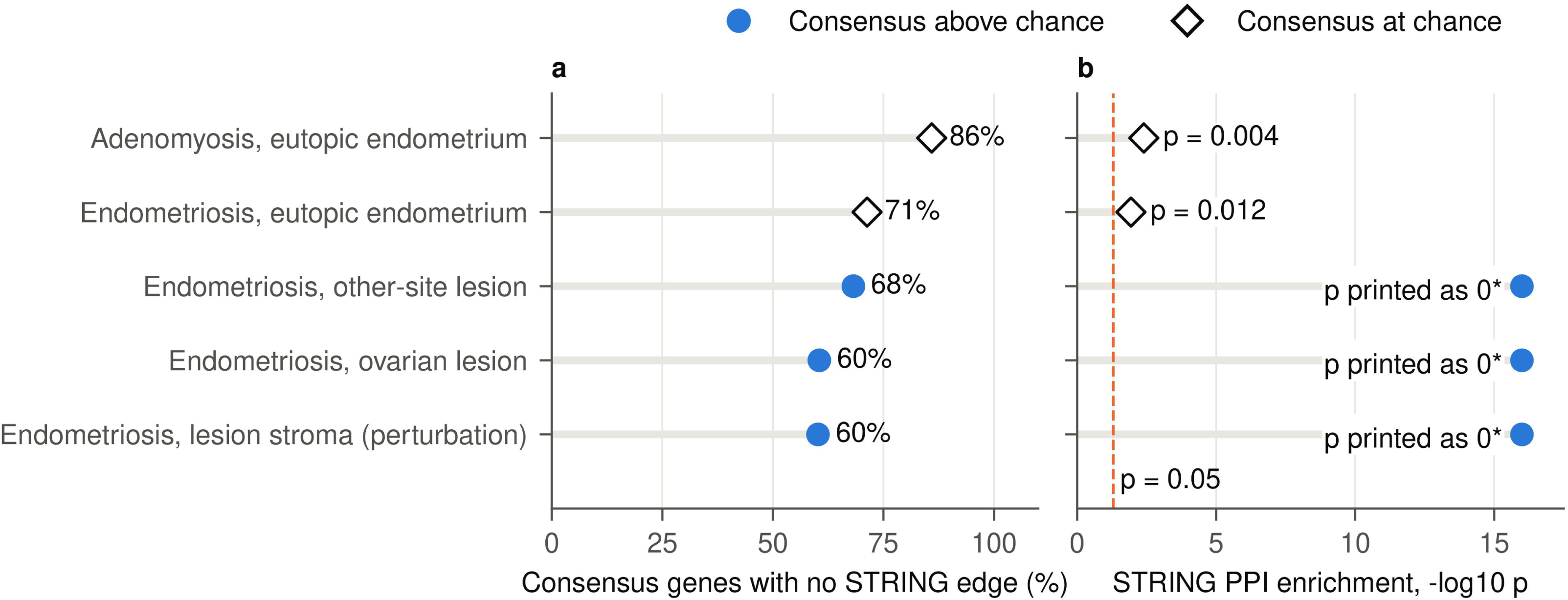
Network statistics in the five strata with an interaction network. **a** Share of consensus genes without any STRING edge at interaction score ≥ 0.700 (genes not mapped by STRING counted as without an edge). **b** STRING protein–protein interaction enrichment p-value. *STRING printed the p-value as 0 for three strata; these are drawn at the right edge and should be read as below the printing limit, not as an exact value. Dashed line, p = 0.05. Symbols as in Fig. 3: the two strata at chance give nominally significant networks in which most genes have no edge

**Fig. 5.**
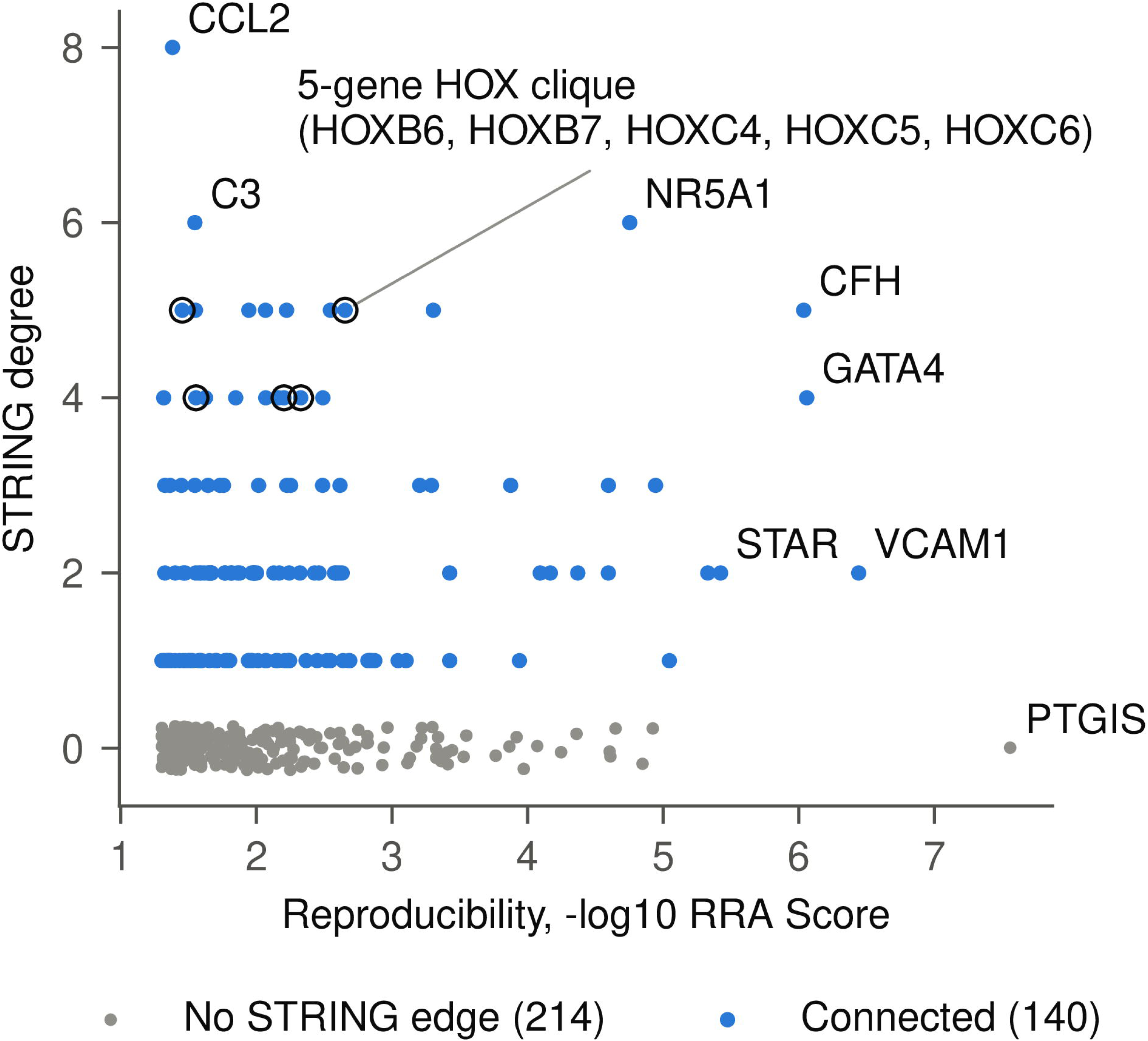
Reproducibility and network degree in the ovarian-lesion stratum. Each point is one of the 354 consensus genes; x, reproducibility as −log10 RRA Score; y, number of STRING edges (score ≥ 0.700) within the consensus network. Grey points: genes without an edge (214, including those not mapped by STRING), jittered vertically; blue points: connected genes (140). Ringed points: the five-gene HOX clique with the highest maximal-clique scores. Labelled: the five most reproducible genes (the Bonferroni-significant genes) and the three genes with the most edges. Spearman ρ = 0.12 (p = 0.021)

### The lesion signature holds in held-out data

In held-out lesion arrays, 76.2–86.9% of the ovarian-lesion consensus genes changed in the same direction as in the atlas, with rank-enrichment AUC 0.73–0.87; in GSE105764, 85.8% and AUC 0.83 (Fig. 6). The other-site-lesion signature gave 82.8–92.7% and AUC 0.72–0.80. The signatures validated in peritoneal and deep lesions as well as in endometriomas, so the evidence is for a lesion-versus-endometrium signal rather than an ovary-specific one. All five Bonferroni-significant genes changed in the same direction, with adjusted p ≤ 7.5 × 10^−11^, in endometriomas against endometrium of women without endometriosis (GSE141549) and in GSE105764 (Online Resource 7); in peritoneal and deep lesions, STAR did not change and GATA4 changed little. When each ovarian file was removed in turn, the consensus ranged from 171 to 477 genes and all five Bonferroni genes remained in it. By contrast, the adenomyosis consensus did not validate in GSE244236 [26] (AUC 0.50; 36 of 60 genes in the same direction, p = 0.078).

**Fig. 6.**
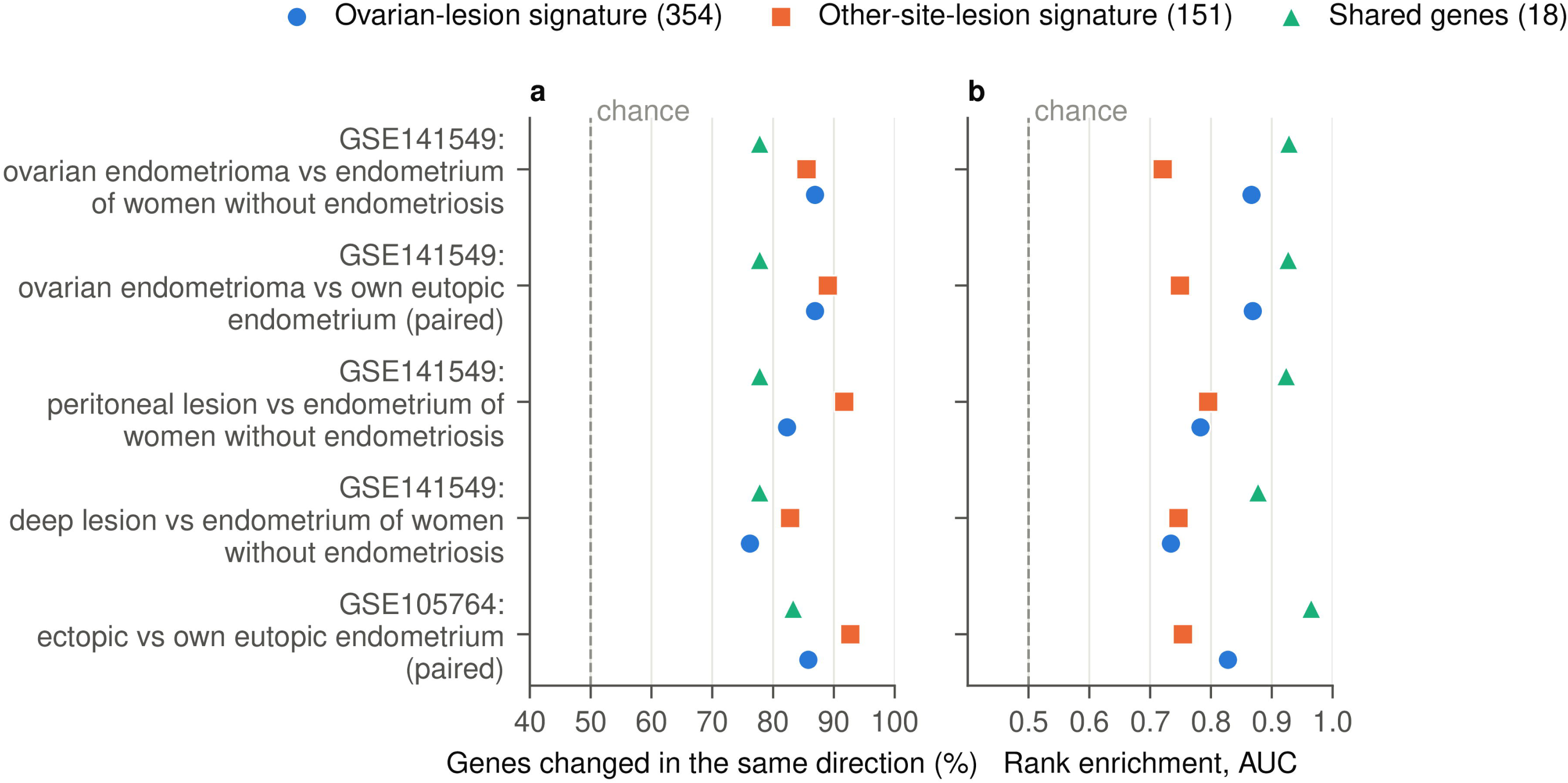
Validation of the lesion signatures in held-out data. Rows are the five held-out comparisons: four from GSE141549, in which the lesion arrays are held out and the endometrium arrays (part of the eutopic-endometrium stratum, not of the lesion strata) are the reference arm, and one from GSE105764. **a** Percentage of signature genes changed in the same direction as in the atlas; dashed line, 50% (chance). **b** Area under the curve (AUC) for the rank enrichment of signature genes; dashed line, 0.5 (chance). Circles: ovarian-lesion signature (354 genes); squares: other-site-lesion signature (151 genes); triangles: the 18 genes shared by both, with the direction taken from the ovarian-lesion stratum

### Lesions share a signature; diseases do not

Of 36 pairs of strata, 7 had enough consensus genes to be tested, and one exceeded chance: other-site lesion and ovarian lesion shared 18 genes against 5.37 expected (p = 4.2 × 10^−6^; q = 3.0 × 10^−5^), including PTGIS (Table 3). The overlap remained significant when any single ovarian file was removed (largest p = 0.0063) and when paired files were analysed as unpaired (scenarios P1–P5 of Online Resource 8: 14–18 shared genes; q ≤ 0.0023), but not when GSE25628 or GSE11691 was removed from the other-site stratum. Four testable pairs crossed diseases: adenomyosis endometrium with each of the three endometriosis strata, and ovarian lesion with PMOS/PCOS skeletal muscle. None exceeded chance (largest: adenomyosis with other-site lesion, 2 shared against 0.63 expected; q = 0.30). No PMOS/PCOS stratum other than skeletal muscle carried enough consensus genes to be tested at all.

**Table 3.** Overlap of consensus genes between strata. **a** Pairs of strata with at least 20 consensus genes each among the genes measured in both. **B** The PMOS/PCOS endometrial-stroma file (GSE171507) under each analysis against the two eutopic-endometrium strata

| **a** |  |  |  |  |  |  |  |  |
| **Stratum A** | **Stratum B** | **Shared genes measured** | **Consensus A/B<sup>a</sup>** | **Shared consensus genes** | **Expected** | **p<sup>b</sup>** | **q<sup>c</sup>** | **Genes** |
|---|---|---|---|---|---|---|---|---|
| Adenomyosis, eutopic endometrium | Endometriosis, other-site lesion | 1544 | 22/44 | 2 | 0.63 | 0.13 | 0.3 | KRT17, MAGT1 |
| Adenomyosis, eutopic endometrium | Endometriosis, eutopic endometrium | 3135 | 38/59 | 0 | 0.72 | 1 | 1 | – |
| Adenomyosis, eutopic endometrium | Endometriosis, ovarian lesion | 2758 | 35/106 | 0 | 1.35 | 1 | 1 | – |
| Endometriosis, other-site lesion | Endometriosis, eutopic endometrium | 4903 | 115/99 | 6 | 2.32 | 0.028 | 0.098 | AOC3, EXT2, FGD4, HNRNPUL2, MYO6, TNKS2 |
| Endometriosis, other-site lesion | Endometriosis, ovarian lesion | 3748 | 117/172 | 18 | 5.37 | 4.2 × 10<sup>-6</sup> | 3.0 × 10<sup>-5</sup> | AEBP1, DPYSL3, ESRP1, FABP4, FZD7, GATA6, HOOK1, HOXB6, ITGB8, MEIS2, MME, MN1, PDLIM3, PLN, PTGIS, SYNPO, TOM1L1, TPD52 |
| Endometriosis, eutopic endometrium | Endometriosis, ovarian lesion | 7314 | 116/200 | 2 | 3.17 | 0.83 | 1 | PRUNE2, RGS5 |
| Endometriosis, ovarian lesion | PMOS/PCOS, skeletal muscle | 927 | 36/24 | 0 | 0.93 | 1 | 1 | – |
| **b** |  |  |  |  |  |  |  |  |
| **Analysis of GSE171507<sup>d</sup>** | **Compared with** | **PMOS/PCOS stroma genes** | **Shared** | **Expected** | **p<sup>b</sup>** | **Genes** |  |  |
| 1: all samples, woman ignored | Endometriosis, eutopic endometrium | 268 | 2 | 3.66 | 0.89 | ATP1A1, CLCN7 |  |  |
| 1: all samples, woman ignored | Adenomyosis, eutopic endometrium | 118 | 4 | 1.67 | 0.084 | ADAM12, IL32, SERPINB2, VCAN |  |  |
| 2: vehicle only, 6 vs 6 | Endometriosis, eutopic endometrium | 51 | 0 | 0.74 | 1 | – |  |  |
| 2: vehicle only, 6 vs 6 | Adenomyosis, eutopic endometrium | 21 | 0 | 0.28 | 1 | – |  |  |
| 3a: woman as blocking factor | Endometriosis, eutopic endometrium | 2 | 0 | 0.03 | 1 | – |  |  |
| 3a: woman as blocking factor | Adenomyosis, eutopic endometrium | 0 | 0 | 0.00 | 1 | – |  |  |
| 3b: pooled per woman, 6 vs 6 | Endometriosis, eutopic endometrium | 12 | 0 | 0.17 | 1 | – |  |  |
| 3b: pooled per woman, 6 vs 6 | Adenomyosis, eutopic endometrium | 5 | 1 | 0.07 | 0.065 | SERPINB2 |  |  |

<sup>a</sup> Counted within the shared genes measured
<sup>b</sup> One-sided hypergeometric test restricted to the genes measured in both
<sup>c</sup> Benjamini–Hochberg across the seven testable pairs
<sup>d</sup> The curated 60-sample GSE171507 recount gives 4 shared genes with adenomyosis endometrium against 1.71 expected (p = 0.090)

### GSE171507: twelve women, sixty samples

Analysis 1, the model of the curated 60-sample recount with no term for the woman, reproduced that recount (Pearson r of p-values 0.999; 406 of 407 significant genes shared) and gave 408 genes at adjusted p < 0.05 (Fig. 7a). Analyses that took the woman as the unit gave 69 genes (vehicle samples only), 4 (woman as blocking factor; within-woman correlation 0.28) and 16 (samples pooled per woman). All 4 genes of analysis 3a were among the 408 of analysis 1.

**Fig. 7.**
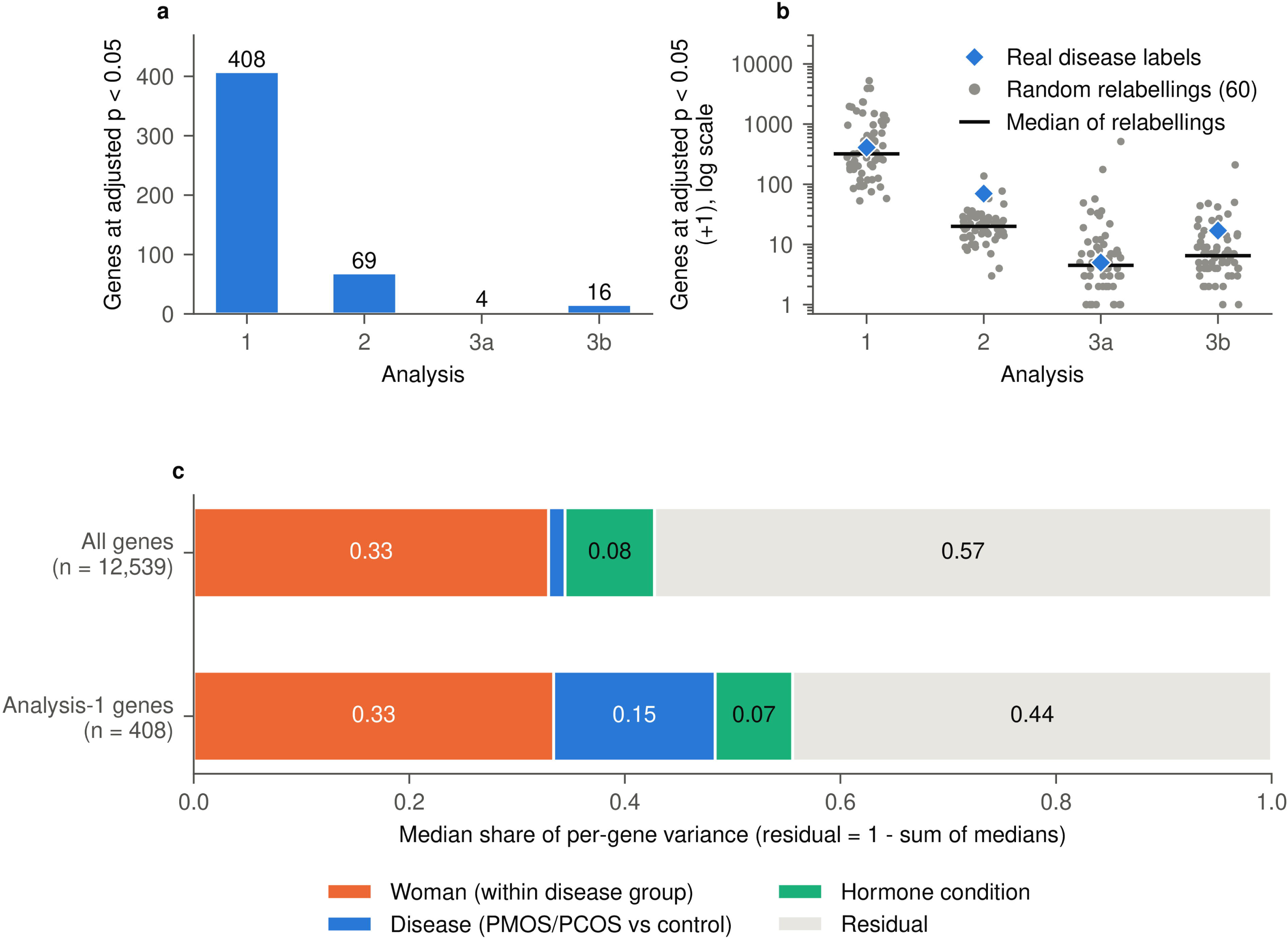
GSE171507 analysed four ways. Six women with PMOS/PCOS and six controls, each contributing endometrial stromal cells under five hormone conditions (60 samples). Analysis 1: all 60 samples, DESeq2 with hormone condition and disease, no term for the woman (the model of the curated 60-sample recount); 2: vehicle samples only, one per woman (6 vs 6); 3a: all 60 samples, limma-voom with the woman as blocking factor; 3b: each woman’s five samples pooled (6 vs 6). **a** Genes at adjusted p < 0.05. **b** Genes at adjusted p < 0.05 after disease labels were reassigned between women (60 balanced relabellings, the true assignment excluded; grey points, jittered; black line, median; diamond, real labels). Log scale; 1 is added to each count so that zero can be drawn. Empirical p: 0.48, 0.066, 0.51 and 0.20 for analyses 1, 2, 3a and 3b on these 60 relabellings; across all 461 relabellings, 0.093 for analysis 2 and 0.19 for analysis 3b. **c** Median share of per-gene variance explained by the woman (within disease group), disease and hormone condition, by sequential sums of squares on variance-stabilised counts, for all genes tested in analysis 1 and for its 408 significant genes. The disease share of all genes (median 0.015) is too small to label

When disease labels were reassigned between women, analysis 1 gave a median of 319.5 genes (range 52–5,267), and 28 of 60 relabellings gave at least as many genes as the real labels (empirical p = 0.48) (Fig. 7b). The woman-level analyses gave medians of 3.5–19 genes under the same 60 relabellings. Across all 461 possible relabellings, the vehicle-only analysis gave a median of 20 genes and 42 relabellings reached at least 69 (exact p = 0.093); the pooled analysis gave a median of 7 and 86 reached at least 16 (p = 0.19). With the woman as blocking factor, 30 of 60 relabellings reached at least 4 genes (p = 0.51). No analysis therefore separated PMOS/PCOS from control women significantly better than random regroupings of the same women (p from 0.093 to 0.51; for analyses 2 and 3b from all 461 relabellings). Restricting relabellings to those with three women of each true group in each arm gave similar medians (Online Resource 9).

Variance followed the women. Across 12,539 genes, the woman explained a median 33% of the per-gene variance, hormone condition 8% and disease 1.5%; among the 408 genes of analysis 1, disease explained 15% and the woman 33% (Fig. 7c). The overlap of this file with the eutopic-endometrium strata was at chance under every analysis: with adenomyosis endometrium, the 4 genes shared under analysis 1 (1.67 expected; p = 0.084) fell to none under analyses 2 and 3a and to 1 (SERPINB2) under analysis 3b (Table 3).

## Discussion

Re-analysed from the sample level, the public transcriptomic data on PMOS/PCOS, endometriosis and adenomyosis support one reproducible signal: the difference between endometriotic lesions and endometrium. It exceeded what random gene lists produce, was shared by ovarian and other-site lesions, and held in held-out lesion data from three lesion sites. The eutopic endometrium of women with endometriosis or adenomyosis, and every aggregated PMOS/PCOS tissue gave consensus sets no larger than random lists of the same sizes. The available designs are consistent with this: disease-versus-control comparisons dominate, while pairing by donor identifiers is shown in the sample descriptions of three series and of none of the lesion-versus-endometrium series.

Sample-level verification changed one cross-disease conclusion. Before verification, eutopic endometrium and ovarian lesions appeared to share a significant set of consensus genes; this overlap depended on three files whose comparisons did not match their stratum. Placed by their verified comparison, the overlap disappeared; returned to their original placement, it reappeared. Nothing in the finished files recorded this. It was found only by reading the GEO sample records, which is why recording the exact comparison and sample identities at the time of analysis heads the reporting checklist (Table 4).

**Table 4.** Reporting checklist for studies that combine public differential-expression data, with the evidence from this study.

| **#** | **Report** | **Evidence in this study** |
|---|---|---|
| 1 | For every file: the exact comparison and the sample identities behind it, recorded at the time of analysis | 36 of 69 curated files needed a change; three misplaced files produced an overlap that disappeared on verification (Table 1; Results) |
| 2 | The number of women, and whether any woman contributes more than one sample; with repeated samples, one sample per woman or the woman in the model | GSE171507: 408 genes with samples treated as independent, median 319.5 under random regroupings of the same women (Fig. 7) |
| 3 | Re-derivation of each file from its source data, and which files could not be reconciled | 21 files re-analysed from GEO data |
| 4 | The consensus size next to the size obtained from random gene lists of the same lengths | Eutopic endometrium: 174 against 183 (Fig. 3) |
| 5 | The share of genes without an interaction next to any network p-value | 71% and 86% without an edge at p = 0.012 and 0.004 (Fig. 4) |
| 6 | All genes tied at the hub-score cut-off, not a top-10 list | 12 genes tied at the tenth MCC value; a top-10 list held 21 genes |
| 7 | Curated-pathway enrichment confirmed by a second route, with the background stated | 4 of 12 curated-pathway terms confirmed by an independent test |
| 8 | Validation in held-out data that share no samples with the discovery files | Lesion signatures validated (Fig. 6); adenomyosis not; no held-out data for eutopic endometrium or PMOS/PCOS tissues |

The lesion signature is robust rather than new. Its leading genes, including the prostacyclin synthase gene PTGIS, agree with earlier reports of altered eicosanoid signalling in lesions [30, 31], and its validation in peritoneal and deep lesions as well as endometriomas indicates a general lesion-versus-endometrium difference rather than an ovary-specific one. Its most reproducible gene had no STRING interaction at the confidence used, and 8 of its 20 most reproducible genes were isolated, so a hub-based reading would have missed them.

Eutopic endometrium was at chance although it had the most samples (eight files, 360 samples). Cycle timing, fertility status and treatment are often unreported or unmatched in these studies [12, 13], and a consensus across such studies is expected to be weak. The PMOS/PCOS data are spread across ten tissues and cell types (30 files from 29 series, at most nine files per tissue); no PMOS/PCOS stratum other than skeletal muscle carried enough consensus genes for a cross-disease test, so the absence of shared signatures between PMOS/PCOS and the endometrial conditions reflects missing data as much as missing biology.

GSE171507 shows how much the handling of repeated samples matters. Treating each woman’s five samples as independent gave 408 genes, but random regroupings of the same twelve women gave as many in about half of the cases; the 60-sample analysis with samples treated as independent is therefore not distinguishable from differences between individual women. Disease is fixed within each woman in this design, so every disease comparison rests on six women per group, and analyses with the woman as the unit returned 4–69 genes, none significantly more than random regroupings gave. The source study reported that PMOS/PCOS and control samples clustered separately regardless of treatment [27]; with the woman explaining about a third of the variance and disease about 1.5%, part of that separation may reflect differences between individual women, which a design of six women per group cannot separate from disease (not tested directly). The general point is established [15]; this dataset shows its size in a file that would otherwise enter a cross-disease comparison.

Network statistics did not separate these situations. The two strata at chance gave nominally significant interaction networks, with 71% and 86% of genes lacking any edge. Reporting the share of isolated genes and a comparison with random gene lists next to any network p-value would make such results interpretable; reporting every gene tied at the tenth hub score, rather than a top-10 list, avoids naming a single hub where 12 genes are tied.

Several limitations apply. The differential-expression files were produced in-house to one written format, and file-level failures elsewhere may differ. STRING expected-edge counts and p-values could be obtained only from STRING itself. Validation was possible only for the lesion strata; no held-out data exist for eutopic endometrium or PMOS/PCOS tissues of comparable design, and the adenomyosis signature did not validate in the only available held-out data, epithelial organoids differentiated in vitro [26], whose composition differs from whole endometrium. Gene names were unified by one fixed rule; names that could not be assigned to a single current gene, including 11 that spreadsheet software had converted to dates (for example, 1-Mar), were kept as given. At least 17 samples appear in more than one file, and the number of distinct women could not be established across the atlas. Curated-pathway terms were few and only partly confirmed by the second route. The consensus threshold (RRA Score < 0.05) is uncorrected except for the five Bonferroni-significant genes. One series used for the other-site stratum (GSE25628) may carry a processing batch that cannot be tested without its raw files.

In conclusion, the public transcriptomic record for these three conditions is thinner than the number of datasets suggests. Lesion-versus-endometrium differences are reproducible; eutopic endometrium and PMOS/PCOS tissues need new studies with matched cycle phase, one sample per woman or paired designs, and recorded comparisons before consensus signatures can be expected.

## Supporting information

Online Resource 1

Online Resource 2

Online Resource 3

Online Resource 4

Online Resource 5

Online Resource 6

Online Resource 7

Online Resource 8

Online Resource 9

## Acknowledgements

The support of Dr. D. Y. Patil Seed Money Grant 25-26 is acknowledged.

## Declarations

## Ethics approval

Not applicable. Only publicly available, de-identified gene-expression data from the Gene Expression Omnibus were analysed; no participants were recruited and no samples were collected.

## Consent to participate and for publication

Not applicable.

## Data availability

All source data are public in the Gene Expression Omnibus under the accessions given in the text and Online Resources. The differential-expression files, the gene-name map, verification and design tables, rank-aggregation outputs, STRING files, GSE171507 re-analysis and all scripts are deposited at Zenodo (version 3.0, https://doi.org/10.5281/zenodo.24335327) [18].

## Code availability

All analysis and verification scripts, with their tests, are included in the Zenodo deposit.

## Author contributions

NA conceived and designed the study, provided training in differential-expression analysis, corrected and verified the differential-expression files, performed the rank aggregation, network and enrichment analyses, and wrote the manuscript. SM and JE generated differential-expression files. HD provided clinical interpretation and critically revised the manuscript. All authors read and approved the final manuscript.

